# Cholera toxin triggers protective IL-22 signaling from ILC3s during *Vibrio cholerae* infection

**DOI:** 10.64898/2026.12.25.776774

**Authors:** Maria de la Paz Gutierrez, Andrew Quach, Isabelle Bursulaya, Phillip N. Doan, Sedelia R. Dominguez, Michael H. Lee, Raminder Singh, Lai Ying Ivy Tam, Claire M. L. Chapman, Jenna L. Hall, Deepshika Ramanan, Manuela Raffatellu, Fabian Rivera-Chávez

## Abstract

Cholera toxin (CT) is the principal mediator of the profuse secretory diarrhea characteristic of cholera and also promotes *Vibrio cholerae* growth during infection. However, how CT contributes to the activation of protective mucosal immune responses during disease remains poorly understood. Here, using a neonatal mouse model of experimental cholera, we show that toxigenic *V. cholerae* infection is accompanied by innate immune activation, including increases in both the abundance of intestinal group 3 innate lymphoid cells (ILC3s) and the proportion of these cells expressing *Il22.* Infection with an isogenic CT-deficient mutant (Δ*ctx*) elicited an attenuated immune response. Purified CT alone did not reproduce the innate immune response or the increased *Il22* expression observed during toxigenic infection, whereas concurrent administration of purified CT during Δ*ctx* infection restored pathogen colonization and increased intestinal *Il22* expression. We further demonstrate that endogenous IL-22 limits intestinal colonization by *V. cholerae* and, independently of pathogen colonization, protects against intestinal fluid accumulation following oral challenge with purified CT. In intestinal epithelial cells, IL-22-mediated protection was associated with increased expression of genes involved in epithelial barrier integrity and electrolyte transport. Moreover, CT enhanced IL-22-dependent expression of the antimicrobial lectin Reg3β during infection, and Reg3β-deficient mice exhibited increased intestinal colonization by *V. cholerae* and more severe diarrheal-like disease. Collectively, our findings identify IL-22-mediated epithelial defense as a protective response to toxigenic infection and suggest that the intestinal innate immune system may exploit the physiological consequences of enterotoxin activity to restrict the expansion of toxigenic diarrheal bacterial pathogens.

## Introduction

Cholera remains a leading cause of diarrheal morbidity and mortality, disproportionately affecting children under five years of age in endemic regions (1, 2). The secretory diarrhea characteristic of cholera is mediated by cholera toxin (CT), which binds ganglioside GM1 on intestinal epithelial cells and delivers an ADP-ribosyltransferase that constitutively activates Gsα. The resulting increase in intracellular cyclic AMP drives chloride secretion and osmotic water loss into the intestinal lumen (3). Beyond its effects on intestinal fluid homeostasis, CT possesses complex immunomodulatory properties and is widely recognized for its potent mucosal adjuvant activity (4, 5). Our previous studies have demonstrated that CT alters the metabolic environment of the small intestine, increasing the availability of host-derived nutrients that promote *V. cholerae* growth during infection (6, 7). Whether these growth-promoting effects of CT also influence mucosal immune recognition and the activation of protective host responses remains unknown.

Interleukin-22 (IL-22) is an epithelial-acting cytokine that promotes intestinal homeostasis and host defense by inducing antimicrobial proteins, mucins, and epithelial repair programs (8, 9). Group 3 innate lymphoid cells (ILC3s) are an important source of IL-22 in the neonatal intestine, making this pathway particularly relevant during early-life infection, given the disproportionate burden of cholera in young children (10, 11). Recent work identified an ILC3–IL-22 signaling axis during experimental cholera and demonstrated that endogenous IL-22 promotes epithelial antimicrobial responses during infection, while administration of exogenous IL-22 promotes remodeling of the small intestinal epithelium and protects neonatal mice against *V. cholerae* colonization and diarrheal disease (12). However, the contribution of CT to the activation of this protective immune response remains undefined.

Given the established effects of CT on intestinal physiology, metabolism, and mucosal immunity, we sought to determine its contribution to endogenous IL-22 signaling during experimental cholera. Specifically, we investigated whether the intestinal immune response observed during toxigenic *V. cholerae* infection could be attributed to direct CT exposure or instead reflected the broader context of infection. We further examined the physiological contribution of endogenous IL-22 and its downstream epithelial effectors to protection against *V. cholerae* colonization and CT-associated intestinal dysfunction in neonatal mice.

## Results

### CT-dependent *V. cholerae* infection induces IL-22-expressing ILC3s

To determine how CT contributes to mucosal immune responses during *V. cholerae* infection, we used the suckling mouse model of cholera. 5-day-old C57BL/6 mice were orally infected with wild-type *V. cholerae*, the isogenic Δ*ctxAB* mutant (hereafter referred to as Δ*ctx*), or Δ*ctx* with concurrent administration of purified CT (Δ*ctx* + CT). Additional groups of mice were mock-infected (mock) or mock-infected with concurrent administration of purified CT (mock + CT). Consistent with our previous observations that CT-induced disease alters the metabolic environment of the small intestine, increasing the availability of host-derived nutrients that promote pathogen growth (6, 7), wild-type *V. cholerae* was recovered at higher levels from the distal small intestine than Δ*ctx*, which lacks the ability to produce CT. Further supporting the growth-promoting activity of CT, co-administration of purified CT during Δ*ctx* infection restored intestinal colonization to levels comparable to those observed during wild-type infection (Fig. 1A).

**Figure 1.**
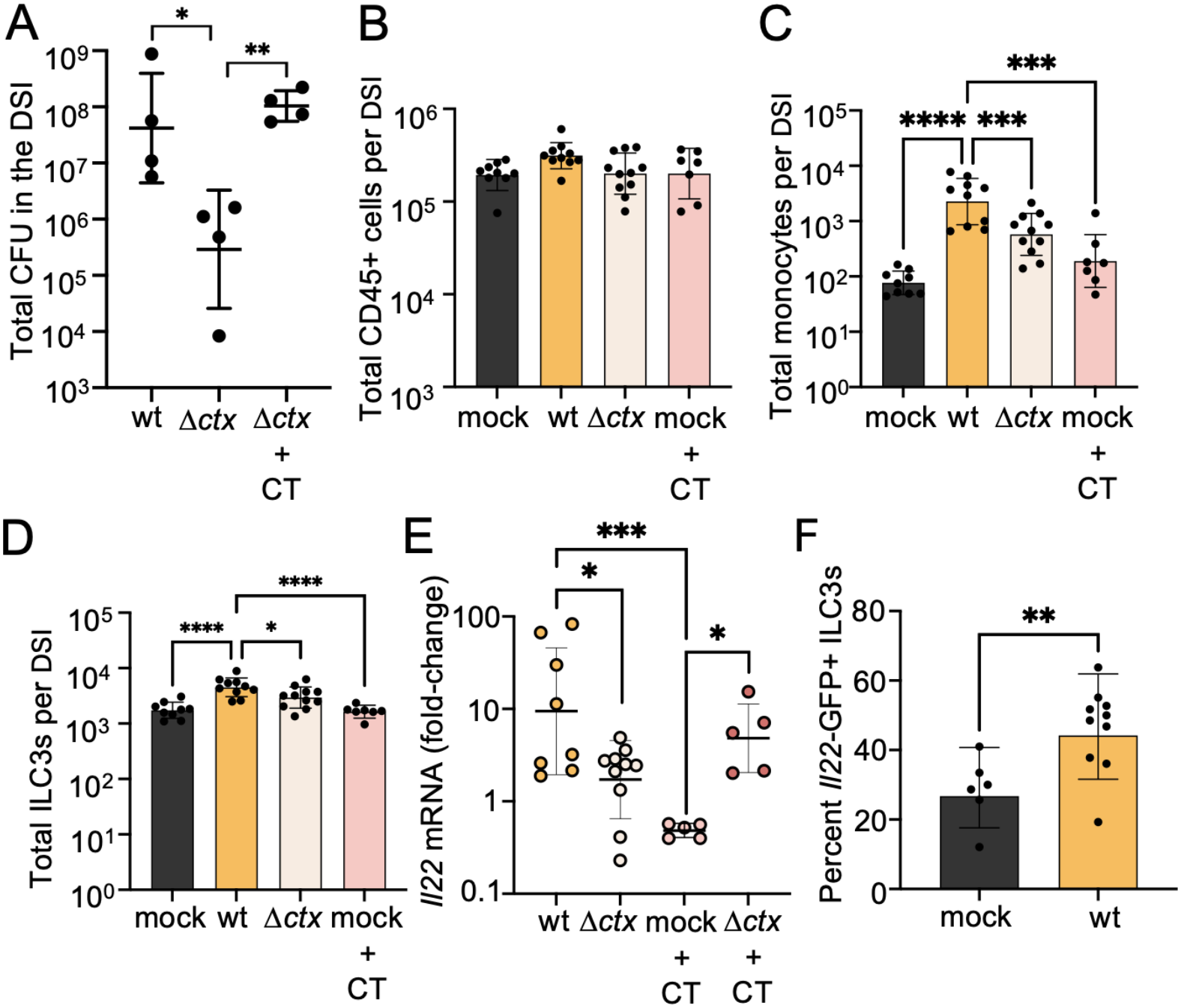
CT-dependent *V. cholerae* infection induces IL-22-expressing ILC3s. (A) Total *V. cholerae* CFU in the distal small intestine (DSI) of 5-day-old C57BL/6 mice infected with wild-type *V. cholerae*, Δ*ctx*, or Δ*ctx* with concurrent administration of purified CT. Total numbers of (B) CD45⁺ cells, (C) monocytes (CD45⁺CD11b⁺Ly6C⁺Ly6G⁻), and (D) ILC3s (Lin⁻CD45⁺CD127⁺RORγt⁺) in the DSI of 5-day-old C57BL/6 mice 22 h after mock infection, infection with wild-type *V. cholerae*, infection with Δ*ctx*, or administration of purified CT alone. (E) *Il22* expression was measured by RT-qPCR in the DSI of mice infected with wild-type *V. cholerae*, infected with Δ*ctx*, treated with purified CT alone, or infected with Δ*ctx* with concurrent administration of purified CT. (F) Percentage of GFP⁺ ILC3s in the distal small intestine of *Il22*-eGFP reporter mice that were mock-infected or infected with wild-type *V. cholerae*. Data are shown as geometric mean ± geometric SD. (A) Log_10_-transformed CFU values were analyzed by one-way ANOVA followed by Dunnett’s multiple comparisons test using Δ*ctx* as the reference group. (B–E) Data were analyzed by one-way ANOVA followed by Tukey’s multiple comparisons test. (F) Data were analyzed using an unpaired *t*-test. \**P* < 0.05, \*\**P* < 0.01, \*\*\**P* < 0.001, and \*\*\*\**P* < 0.0001.

We next investigated whether CT-dependent *V. cholerae* infection influences innate immune responses in the small intestine. To this end, we quantified intestinal immune cell populations by flow cytometry in the distal small intestine of 5-day-old C57BL/6 mice 22 hours after mock infection, infection with wild-type *V. cholerae*, or infection with Δ*ctx* (Fig. S1A and Fig. S1B). We observed a higher number of CD45⁺ cells in mice infected with wild-type *V. cholerae* than in mock-infected mice (Fig. 1B). Specifically, the numbers of monocytes (CD45^+^CD11b^+^Ly6C^+^Ly6G^−^), neutrophils (CD45^+^CD11b^+^Ly6C^+^Ly6G^+^), and ILC3s (Lin^−^CD45^+^CD127^+^RORγt^+^) were significantly higher during wild-type infection than during mock or Δ*ctx* infection (Fig. 1C, Fig. 1D and Fig. S1C). In contrast, the number of ILC2s was not significantly increased during wild-type infection relative to mock infection (Fig. S1D), indicating that the intestinal immune response was characterized by selective increases in monocytes, neutrophils, and ILC3s.

Given the well-established immunomodulatory properties of CT (4, 5), we next asked whether direct exposure to CT was sufficient to account for the changes in immune cell populations observed during toxigenic *V. cholerae* infection. To address this question, 5-day-old C57BL/6 mice were orally administered purified CT, and the same immune cell populations were quantified by flow cytometry in the distal small intestine 22 hours after treatment. Oral administration of purified CT did not reproduce the increases in monocytes, neutrophils, or ILC3s observed during wild-type infection (Fig. 1C, Fig. 1D and Fig. S1C). These findings indicate that direct exposure to CT alone is insufficient to elicit the innate immune response observed during toxigenic *V. cholerae* infection within the acute experimental period.

ILC3s are an important source of IL-22 in the intestinal mucosa, and IL-22 acts on intestinal epithelial cells to promote antimicrobial and barrier-protective programs (8–10). We next asked whether CT-dependent *V. cholerae* infection induces *Il22* expression in the small intestine. To address this question, we measured *Il22* expression by RT-qPCR in distal small intestinal tissue from mice infected with wild-type *V. cholerae*, infected with Δ*ctx*, infected with Δ*ctx* with concurrent administration of purified CT, or administered purified CT alone. Wild-type *V. cholerae* infection elicited significantly higher *Il22* expression than Δ*ctx* infection (Fig. 1E). Purified CT administered in the absence of infection did not elicit the increase in *Il22* expression observed during wild-type infection. In contrast, mice administered purified CT concurrently with Δ*ctx* infection exhibited significantly higher intestinal *Il22* expression than mice treated with purified CT alone (Fig. 1E). Thus, the induction of *Il22* during toxigenic *V. cholerae* infection cannot be explained by direct exposure to CT alone.

Several immune cell populations can produce IL-22, including ILC3s, Th17 cells, Th22 cells, γδ T cells, and natural killer cells (8, 9). Given the abundance of ILC3s in the neonatal intestine and the increase in their numbers during wild-type *V. cholerae* infection (Fig. 1D), we next examined whether infection induced *Il22* expression within this population. We infected neonatal *Il22*-eGFP reporter mice with wild-type *V. cholerae* and quantified the percentage of GFP-expressing ILC3s in the distal small intestine by flow cytometry. Consistent with recent observations (12), we found that a significantly greater percentage of ILC3s expressed GFP in infected mice than in mock-infected controls (Fig. 1F). Given the concomitant increase in total intestinal ILC3 numbers (Fig. 1D), the increase in the proportion of GFP⁺ ILC3s likely underestimates the magnitude of the increase in the absolute number of *Il22*-expressing ILC3s during infection.

### IL-22 limits bacterial burden and CT-induced epithelial dysfunction

Recent work demonstrated that administration of recombinant IL-22 (IL-22Fc) protects neonatal mice against V. cholerae colonization and diarrheal disease (12). Having established that toxigenic *V. cholerae* infection induces *Il22* expression in the neonatal small intestine, we next investigated the functional contribution of endogenous IL-22 to host defense. We orally infected 5-day-old C57BL/6, *Il22*+/−, and *Il22*−/− mice with wild-type *V. cholerae* and quantified bacterial burden in the proximal small intestine. *Il22*−/− mice harbored significantly higher bacterial burdens than their heterozygous littermates (Fig. 2A), indicating that endogenous IL-22 contributes to limiting intestinal colonization during infection.

**Figure 2.**
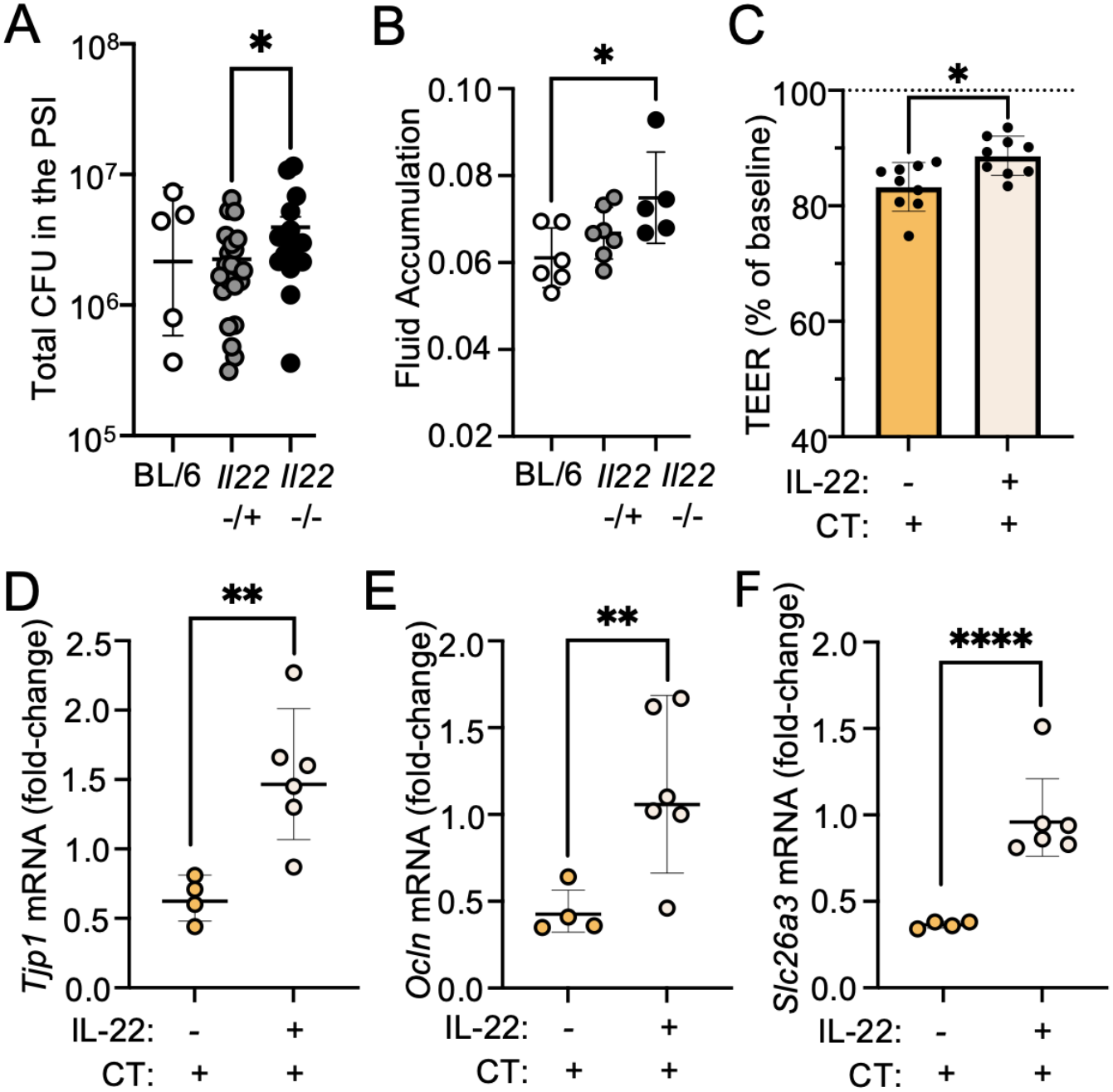
IL-22 limits *V. cholerae* burden and CT-associated epithelial dysfunction. (A) 5-day-old C57BL/6, *Il22*+/−, and *Il22*−/− mice were infected with wild-type *V. cholerae*, and total bacterial burden in the proximal small intestine (PSI) was determined 22 h post-infection. (B) Intestinal fluid accumulation was measured in C57BL/6, *Il22*+/−, and *Il22*−/− mice following oral administration of purified CT. (C) Transepithelial electrical resistance (TEER) was measured in IEC-6 monolayers pretreated with recombinant mouse IL-22 or PBS for 4 h and subsequently exposed to CT for 2 h. Values are expressed as percentages of baseline. Expression of (D) *Tjp1*, (E) *Ocln*, and (F) *Slc26a3* was measured by RT-qPCR in IEC-6 cells pretreated with recombinant IL-22 or PBS and subsequently exposed to CT under the same conditions. Data are shown as geometric mean ± geometric SD for CFU and RT-qPCR data and as mean ± SD for fluid accumulation and TEER. One-way ANOVA followed by Dunnett’s or Tukey’s multiple comparisons test was used for comparisons among more than two groups. An unpaired *t*-test or Mann–Whitney test was used for two-group comparisons, as appropriate. \**P* < 0.05, \*\**P* < 0.01, and \*\*\*\**P* < 0.0001.

In addition to inducing antimicrobial defense programs, IL-22 regulates several aspects of intestinal epithelial physiology, including barrier integrity, epithelial repair, and electrolyte transport (9, 13). We therefore asked whether endogenous IL-22 influences intestinal susceptibility to the diarrheagenic activity of CT independently of *V. cholerae* colonization. To address this question, we orally administered purified CT to neonatal C57BL/6, *Il22*+/−, and *Il22*−/− mice and quantified intestinal fluid accumulation. Following oral administration of purified CT, Il22−/− mice exhibited significantly greater intestinal fluid accumulation than their wild-type littermate controls (Fig. 2B). Because these animals were challenged with purified CT in the absence of infection, the increased fluid accumulation in *Il22*−/− mice cannot be attributed to differences in bacterial burden. These findings demonstrate that endogenous IL-22 limits both intestinal *V. cholerae* colonization during infection and intestinal fluid accumulation in response to CT.

To examine the protective effects of IL-22 directly on intestinal epithelial cells, we assessed transepithelial electrical resistance (TEER) in IEC-6 monolayers pretreated with recombinant IL-22 or PBS for 4 hours and subsequently exposed to CT for 2 hours. Monolayers pretreated with recombinant IL-22 exhibited significantly higher TEER following CT exposure than PBS-pretreated monolayers exposed to CT (Fig. 2C). We next examined the expression of epithelial genes associated with intestinal barrier integrity and electrolyte transport under the same treatment conditions. IL-22 pretreatment increased the expression of *Tjp1* and *Ocln*, which encode the tight junction-associated proteins ZO-1 and occludin, respectively (Fig. 2D and Fig. 2E). IL-22 pretreatment also increased the expression of *Slc26a3*, which encodes the apical chloride-bicarbonate exchanger DRA (Fig. 2F). IL-22-dependent regulation of *Slc26a3* has recently been shown to contribute to intestinal electrolyte and fluid homeostasis during enteric infection (13), suggesting a potential mechanism by which IL-22 limits CT-induced intestinal fluid accumulation. Collectively, these findings demonstrate a protective effect of IL-22 on intestinal epithelial cells during CT exposure.

### IL-22-dependent Reg3β contributes to protection against experimental cholera

A well-established function of IL-22 in intestinal host defense is the induction of epithelial antimicrobial proteins, including the antimicrobial lectins Reg3β and Reg3γ (14). We therefore asked whether the induction of *Il22* during toxigenic *V. cholerae* infection was accompanied by increased expression of these epithelial antimicrobial defenses.

We first examined *Reg3b* expression in the proximal and distal small intestine of neonatal mice infected with wild-type *V. cholerae*, infected with Δ*ctx*, infected with Δ*ctx* with concurrent administration of purified CT, or administered purified CT alone. Wild-type *V. cholerae* infection elicited robust *Reg3b* expression in both the proximal and distal small intestine, whereas expression was significantly lower in mice infected with Δ*ctx* (Fig. 3A and Fig. S2A). Purified CT administered in the absence of infection elicited substantially lower *Reg3b* expression than that observed during wild-type infection. In contrast, co-administration of purified CT during Δ*ctx* infection restored *Reg3b* expression in both regions of the small intestine (Fig. 3A and Fig. S2A). This pattern of *Reg3b* expression across the four experimental groups was consistent with that observed for *Il22* (Fig. 1E).

**Figure 3.**
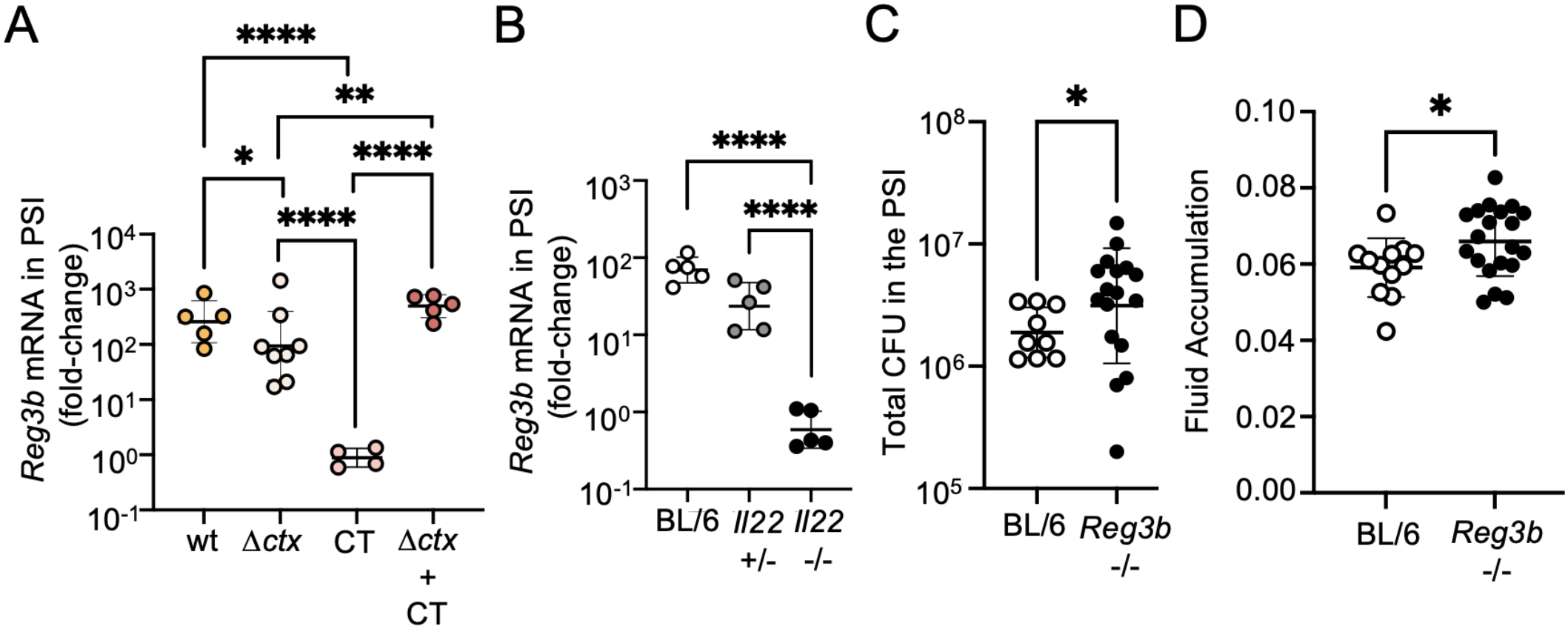
Reg3β is an IL-22-dependent effector that limits *V. cholerae* colonization and toxin-associated disease. (A) *Reg3b* expression was measured by RT-qPCR in the proximal small intestine (PSI) of mice infected with wild-type *V. cholerae*, infected with Δ*ctx*, treated with purified CT alone, or infected with Δ*ctx* with concurrent administration of purified CT. (B) *Reg3b* expression was measured by RT-qPCR in the PSI of C57BL/6, *Il22*+/−, and *Il22*−/− mice infected with wild-type *V. cholerae*. (C) Total *V. cholerae* CFU in the PSI of *Reg3b*−/− mice and their wild-type C57BL/6 littermates 22 h after infection with wild-type *V. cholerae*. (D) Intestinal fluid accumulation in *Reg3b*−/− mice and their wild-type C57BL/6 littermates infected with wild-type *V. cholerae*. Data are shown as geometric mean ± geometric SD for CFU and RT-qPCR data and as mean ± SD for fluid accumulation. One-way ANOVA followed by Tukey’s multiple comparisons test was used for comparisons among more than two groups. An unpaired *t*-test or Mann–Whitney test was used for two-group comparisons, as appropriate. \**P* < 0.05, \*\**P* < 0.01, and \*\*\*\**P* < 0.0001.

To determine whether the induction of *Reg3b* during *V. cholerae* infection was dependent on endogenous IL-22, we measured *Reg3b* expression in the proximal and distal small intestine of C57BL/6, *Il22*+/−, and *Il22*−/− neonatal mice infected with wild-type *V. cholerae*. Consistent with recent observations (12), robust *Reg3b* expression was observed in wild-type and *Il22*+/− littermate controls, whereas *Reg3b* expression was markedly reduced in both regions of the small intestine in *Il22*−/− mice (Fig. 3B and Fig. S2B), demonstrating that *Reg3b* expression during *V. cholerae* infection is dependent on IL-22.

We next asked whether Reg3β contributes to host protection during experimental cholera. We orally infected neonatal *Reg3b*−/− mice and their wild-type C57BL/6 littermates with wild-type *V. cholerae* and quantified bacterial burden in the proximal small intestine and intestinal fluid accumulation. Following infection, *Reg3b*−/− mice exhibited significantly higher bacterial burdens in the proximal small intestine than their wild-type littermates (Fig. 3C). The increased bacterial burden in *Reg3b*−/− mice was accompanied by significantly greater intestinal fluid accumulation (Fig. 3D). These findings identify Reg3β as an IL-22-dependent epithelial effector that contributes to protection against *V. cholerae* colonization and diarrheal disease in neonatal mice.

We also examined the expression of *Reg3g*, which encodes the antimicrobial lectin Reg3γ, and *S100a8* and *S100a9*, which encode the two subunits of the antimicrobial protein calprotectin. Expression of these genes has previously been shown to be regulated by IL-22 during enteric infection (15). We therefore examined their expression in the distal small intestine under the same infection and CT-treatment conditions. Similar to *Reg3b*, *Reg3g* expression was significantly higher during wild-type *V. cholerae* infection than during Δ*ctx* infection, and increased *Reg3g* expression was observed when purified CT was administered concurrently with Δ*ctx* infection (Fig. S2C). Purified CT alone did not reproduce the induction of *Reg3g* observed during toxigenic infection. Furthermore, *Reg3g* expression was markedly reduced in *Il22*−/− mice infected with wild-type *V. cholerae* relative to infected control animals (Fig. S2D). In contrast, neither *S100a8* nor *S100a9* exhibited the same pattern of expression across the four experimental groups as the Reg3 antimicrobial lectins (Fig. S2E and Fig. S2F). Together, these findings demonstrate that toxigenic *V. cholerae* infection engages an endogenous IL-22-dependent epithelial antimicrobial defense program characterized by the induction of Reg3 antimicrobial lectins and establish a physiological contribution of Reg3β to host protection during experimental cholera.

## Discussion

Cholera toxin is best known for its ability to disrupt intestinal electrolyte and fluid homeostasis, thereby causing the profuse secretory diarrhea characteristic of cholera. CT also possesses immunomodulatory properties, which have been extensively studied in the context of its activity as a mucosal adjuvant (4, 5). Here, we identify an additional dimension of CT-associated disease by demonstrating that toxigenic *V. cholerae* infection elicits a protective innate immune response in the neonatal small intestine that is not recapitulated by infection with a CT-deficient *V. cholerae* mutant or by administration of purified CT alone. This response is characterized by increased numbers of ILC3s, increased *Il22* expression within this population, and the induction of IL-22-dependent epithelial antimicrobial defenses. Concurrent administration of purified CT during Δ*ctx* infection elicited significantly higher intestinal *Il22* expression than administration of purified CT alone, indicating that CT contributes to the induction of IL-22 in the context of infection rather than through direct toxin exposure alone. Using genetically deficient mice, we further demonstrate that endogenous IL-22 and Reg3β contribute to protection against experimental cholera.

Recent work demonstrated that *V. cholerae* infection induces ILC3-derived IL-22 and that administration of IL-22Fc protects neonatal mice from experimental cholera through remodeling of the small intestinal epithelium, including the differentiation of secretory epithelial cell populations (12). Consistent with these observations, we found that *V. cholerae* infection increases both the abundance of intestinal ILC3s and the proportion of these cells expressing *Il22*. Thus, our data support a model in which these concurrent increases contribute to the robust induction of intestinal *Il22* expression during toxigenic infection, thereby limiting pathogen expansion and attenuating disease. Importantly, our study identifies a previously unrecognized role for CT in the activation of this protective ILC3–IL-22 response during *V. cholerae* infection. Our previous studies have demonstrated that CT alters the intestinal metabolic environment and promotes *V. cholerae* growth during infection (6, 7). Although CT possesses well-established immunomodulatory properties, administration of purified CT alone was insufficient to elicit the innate immune response observed during toxigenic *V. cholerae* infection within the 22-hour experimental period. Collectively, these observations raise the possibility that the intestinal innate immune system detects toxin-enhanced bacterial metabolic activity and growth. We propose that CT-mediated remodeling of the intestinal metabolic environment promotes the generation of bacterial signals that engage protective mucosal immunity. The nature of these signals and how they lead to ILC3 activation remain to be determined.

An important finding of our study is that endogenous IL-22 contributes to protection against experimental cholera in two distinct contexts. First, IL-22 limits bacterial burden in the small intestine during *V. cholerae* infection. Second, IL-22 limits intestinal fluid accumulation following exposure to purified CT, independently of bacterial colonization. The latter observation is particularly noteworthy because it demonstrates a protective function of endogenous IL-22 even in the absence of an infection-associated increase in *Il22* expression. Thus, IL-22 present in the neonatal intestine contributes to epithelial resistance to CT-induced disease, in addition to its role in antimicrobial defense during infection.

Consistent with this protective function, we found that IL-22-treated intestinal epithelial monolayers exhibited higher transepithelial electrical resistance following CT exposure and increased expression of genes associated with epithelial barrier integrity and electrolyte transport. Indeed, recent work using *Citrobacter rodentium* has demonstrated an important role for IL-22 in maintaining intestinal fluid homeostasis through regulation of *Slc26a3* (13). Our observation that IL-22 increases *Slc26a3* expression during CT exposure suggests that the protective effects of IL-22 on intestinal fluid homeostasis may extend beyond attaching and effacing bacterial infections. The relative contributions of tight junction regulation and electrolyte transport to IL-22-mediated protection against CT-induced fluid accumulation remain to be established.

Our findings also identify Reg3β as a component of the endogenous epithelial antimicrobial response to *V. cholerae* infection. The marked reduction in *Reg3b* expression in infected *Il22*−/− mice demonstrates its dependence on endogenous IL-22, while the increased bacterial burden in *Reg3b*−/− mice reveals a protective role for this antimicrobial lectin during infection. The induction of *Reg3g* further indicates that IL-22 activates a broader epithelial antimicrobial program during experimental cholera. Together, these antimicrobial responses and the effects of IL-22 on epithelial physiology contribute to host protection against intestinal colonization and toxin-associated diarrheal disease.

Suzuki et al. recently demonstrated that Reg3β contributes to the protection against experimental cholera conferred by administration of an IL-22–Fc fusion protein (IL-22Fc) (12). In the absence of IL-22Fc treatment, however, the authors found comparable *V. cholerae* numbers in both the proximal and distal small intestine of *Reg3b*−/− mice and their heterozygous littermates, suggesting that physiological levels of Reg3β may have been insufficient to restrict colonization under their experimental conditions. In the present study, we found that *Reg3b*−/− mice exhibited significantly higher bacterial burdens in the proximal small intestine and greater intestinal fluid accumulation than their wild-type littermates in the absence of exogenous IL-22 administration. The basis for this discrepancy remains unclear, but one possibility is that differences in intestinal microbiota composition between the two studies influence baseline expression of epithelial antimicrobial defense programs prior to infection. Nevertheless, our findings demonstrate that endogenous Reg3β can contribute to host protection during experimental cholera.

Collectively, our findings establish endogenous IL-22 signaling as an important component of intestinal host defense during experimental cholera. Importantly, we found that toxigenic *V. cholerae* infection, but not direct exposure to CT alone, elicits a protective mucosal immune response characterized by IL-22-dependent epithelial defenses that limit bacterial burden and toxin-associated diarrheal disease. Our findings suggest that the intestinal innate immune system may exploit the physiological consequences of enterotoxin activity to detect toxin-enhanced bacterial metabolism and growth, thereby restricting the expansion of toxigenic diarrheal bacterial pathogens.

## Methods

### Bacterial strains and growth conditions

*V. cholerae* strains used in this study are listed in Table S1. *Vibrio cholerae* El Tor C6706 wild-type (WT) and the isogenic Δ*ctxAB* mutant were used in this study (6). Strains were grown aerobically at 37°C on Luria–Bertani (LB) agar or in LB broth supplemented with streptomycin (100 μg/mL), unless otherwise indicated. For mouse infections, *V. cholerae* was grown overnight in LB broth without antibiotics.

### Animal care and ethics

All animal experiments were approved by the Institutional Animal Care and Use Committee (IACUC) at the University of California, San Diego (protocol number S20112). Animals were maintained under standard housing and husbandry conditions provided by the UC San Diego Animal Care Program, including environmental enrichment. Group sizes varied depending on litter size. Each animal experiment included mice from at least two independent litters. Sample sizes were selected to minimize animal use while accounting for biological variability.

Neonatal mice were anesthetized with isoflurane using the open-drop method. Animals were monitored at least three times daily for signs of morbidity or distress, including reduced activity, labored breathing, discoloration, and weight loss. Animals exhibiting signs of morbidity or distress were immediately euthanized in accordance with the approved IACUC protocol. Animals euthanized before the experimental endpoint due to health concerns were excluded from the analysis. Neonatal mice were euthanized by isoflurane overdose, followed by cervical dislocation as a secondary method of euthanasia. All euthanasia procedures were conducted in accordance with the American Veterinary Medical Association (AVMA) Guidelines for the Euthanasia of Animals.

### Suckling mouse model

C57BL/6 wild-type mice were purchased from Jackson Laboratory. *Il22*−/− mice were provided by Genentech, Inc., and *Il22*-eGFP mice were provided by Dr. Greg Sonnenberg at the University of California, Los Angeles (UCLA). The mice were maintained as breeding colonies at UC San Diego. *Reg3b*−/− mice on a C57BL/6 background were previously described (16) and maintained as breeding colonies at UC San Diego. 5- to 7-day-old pups were separated from their dams 1 h before infection or treatment. Pups were administered 1 × 10^6^ CFU *V. cholerae* or 10 μg purified cholera toxin (CT; List Biological Laboratories, cat. no. 100B) in 50 μL LB by intragastric inoculation and maintained at 30°C. Where indicated, pups infected with Δ*ctxAB* received purified CT concurrently with infection. At 22 h post-infection or treatment, pups were euthanized and gastrointestinal tracts were aseptically removed. The small intestine was divided into proximal and distal halves, and luminal contents from each segment were collected in 1 mL sterile PBS. Intestinal tissues were snap-frozen in liquid nitrogen. Pup body weights were recorded before gastrointestinal tract collection, and gastrointestinal tract weights were recorded after collection to calculate fluid accumulation, defined as gut weight/(body weight − gut weight). Bacterial burdens were determined by serial dilution of intestinal contents and plating on LB agar.

### Flow cytometry

Distal small intestines from 5-day-old pups were aseptically removed, luminal contents were expelled, and tissues were collected in RPMI medium. Tissues were cut into 1–2 mm pieces and digested for 25 min at 37°C with shaking in 15 mL RPMI containing 1% FBS, 1 mg/mL type VIII collagenase, and 0.5 μg/mL DNase. Digested tissues were passed through a 40 μm cell strainer, pelleted at 1,500 rpm for 10 min at 4°C, and resuspended in RPMI containing 5% FBS. Cell suspensions were transferred to 96-well plates, centrifuged, and resuspended in PBS containing 2% FBS and TruStain FcX anti-mouse CD16/32 antibody (BioLegend, cat. no. 101320). After incubation for 15 min at 4°C, cells were stained with fluorophore-conjugated antibodies against CD45, TCRβ, TCRγδ, CD11b, Ly6C, Ly6G, NK1.1, CD19, CD8α, CD90.2, and CD127 for 35 min at 4°C in the dark. Cell viability was assessed using Zombie UV Fixable Viability Dye. Cells were washed and subsequently fixed using the eBioscience Foxp3/Transcription Factor Staining Buffer Set according to the manufacturer’s instructions. For intracellular staining, cells were permeabilized in eBioscience Permeabilization Buffer for 1 h at room temperature and stained with antibodies against RORγ and GATA3. Flow cytometry data were acquired using a BD LSR II flow cytometer and analyzed using FlowJo software (version 10).

### RNA extraction and RT-qPCR

Snap-frozen proximal and distal small intestinal tissues were placed in Green RINO tubes (Next Advance) containing 1 mL TRIzol reagent (Invitrogen, cat. no. 15596018) and homogenized for 5 min using a Bullet Blender Storm Pro homogenizer at speed 10. Homogenates were transferred to new tubes, mixed with 200 μL chloroform, shaken vigorously, and incubated for 15 min at room temperature. Samples were centrifuged at 12,000g for 15 min at 4°C, and the aqueous phase was transferred to a new tube. After addition of 500 μL 70% ethanol, samples were transferred to RNeasy Micro columns (QIAGEN, cat. no. 74004), and RNA isolation was completed according to the manufacturer’s instructions.

RNA from IEC-6 cells was isolated using the RNeasy Micro Kit (QIAGEN, cat. no. 74004) according to the manufacturer’s instructions. RNA concentration and purity were measured using a NanoDrop spectrophotometer. RNA samples were diluted to 10 ng/μL and stored at −80°C until use.

RT-qPCR was performed using the SuperScript III Platinum One-Step qRT-PCR Kit (Invitrogen, cat. no. 12574026) according to the manufacturer’s instructions. Reactions were performed with two technical replicates per sample using 2 μL template RNA per reaction on a CFX Opus 384 Real-Time PCR System (Bio-Rad). Primer sequences are listed in Table S1. Gene expression was normalized to *Actb*, encoding β-actin, using the 2^−ΔΔCt^ method.

### Cell culture and transepithelial electrical resistance measurements

IEC-6 cells were maintained in Dulbecco’s modified Eagle’s medium (DMEM; Corning, cat. no. 10-013-CV) supplemented with 10% fetal bovine serum and 1% penicillin–streptomycin at 37°C in 5% CO_2_. Cells were seeded onto Transwell inserts (Corning, cat. no. 3470) at 1.5 × 10^5^ cells per well and maintained for 14 days to establish polarized monolayers.

Monolayers were treated with recombinant mouse IL-22 (100 ng/mL; R&D Systems, cat. no. 582-ML) or PBS for 4 h before addition of CT (100 μg/mL). Transepithelial electrical resistance (TEER) was measured using an EVOM2 epithelial voltohmmeter (World Precision Instruments) before IL-22 or PBS treatment, immediately before CT addition, and 2 h after CT exposure. TEER values were normalized to baseline measurements for each monolayer.

### Statistical analysis

Statistical analyses were performed using GraphPad Prism version 10. Comparisons between two groups were performed using an unpaired *t*-test for parametric data or a Mann–Whitney test for nonparametric data. Comparisons among three or more groups were performed using one-way ANOVA followed by Tukey’s or Dunnett’s multiple comparisons test, as appropriate. Statistical analyses of CFU data were performed on log-transformed values. Data are presented as geometric mean ± geometric SD or arithmetic mean ± SD, as indicated in the corresponding figure legends. Differences were considered statistically significant at *P* < 0.05.

## Acknowledgements

F.R.-C. is funded by UC San Diego and the UC San Diego/San Diego Digestive Diseases Research Center (DK120515). We thank Genentech, Inc. (South San Francisco, CA) for providing the *Il22*−/− mice, and Dr. Greg Sonnenberg at the University of California, Los Angeles (UCLA) for providing the *Il22*-eGFP reporter mouse lines.

---

**Supplementary Figure 1.**
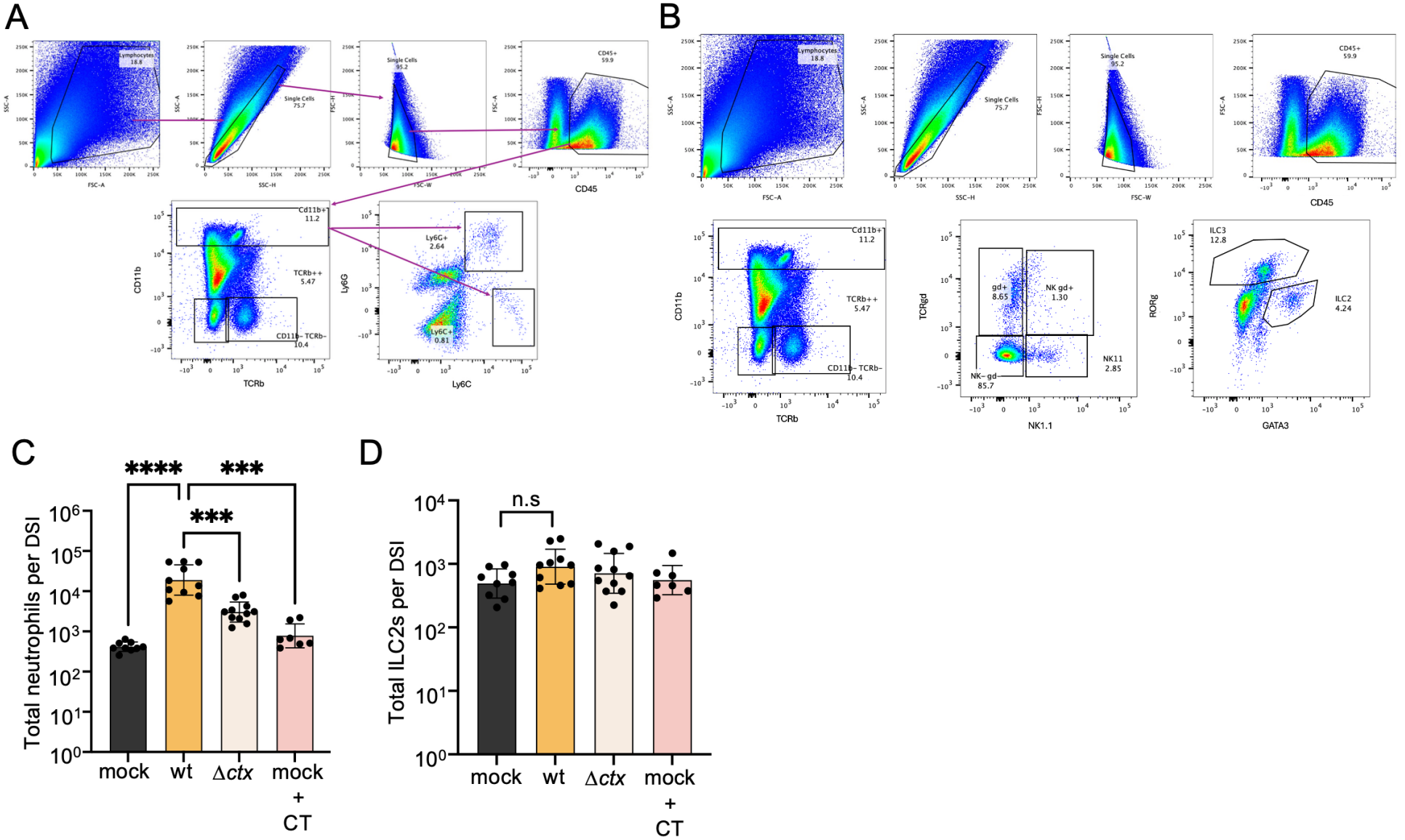
Flow cytometry gating strategies and innate immune cell recruitment during *V. cholerae* infection. Representative flow cytometry gating strategies used to identify (A) myeloid cell populations and (B) innate lymphoid cell populations in the distal small intestine (DSI) of 5-day-old C57BL/6 mice. Total numbers of (C) neutrophils (CD45⁺CD11b⁺Ly6C⁺Ly6G⁺) and (D) ILC2s in the DSI of 5-day-old C57BL/6 mice 22 h after mock infection, infection with wild-type *V. cholerae*, infection with Δ*ctx*, or administration of purified CT alone. Data are shown as geometric mean ± geometric SD. Data in (C) and (D) were analyzed by one-way ANOVA followed by Tukey’s multiple comparisons test. \*\*\**P* < 0.001 and \*\*\*\**P* < 0.0001. n.s., not significant.

**Supplementary Figure 2.**
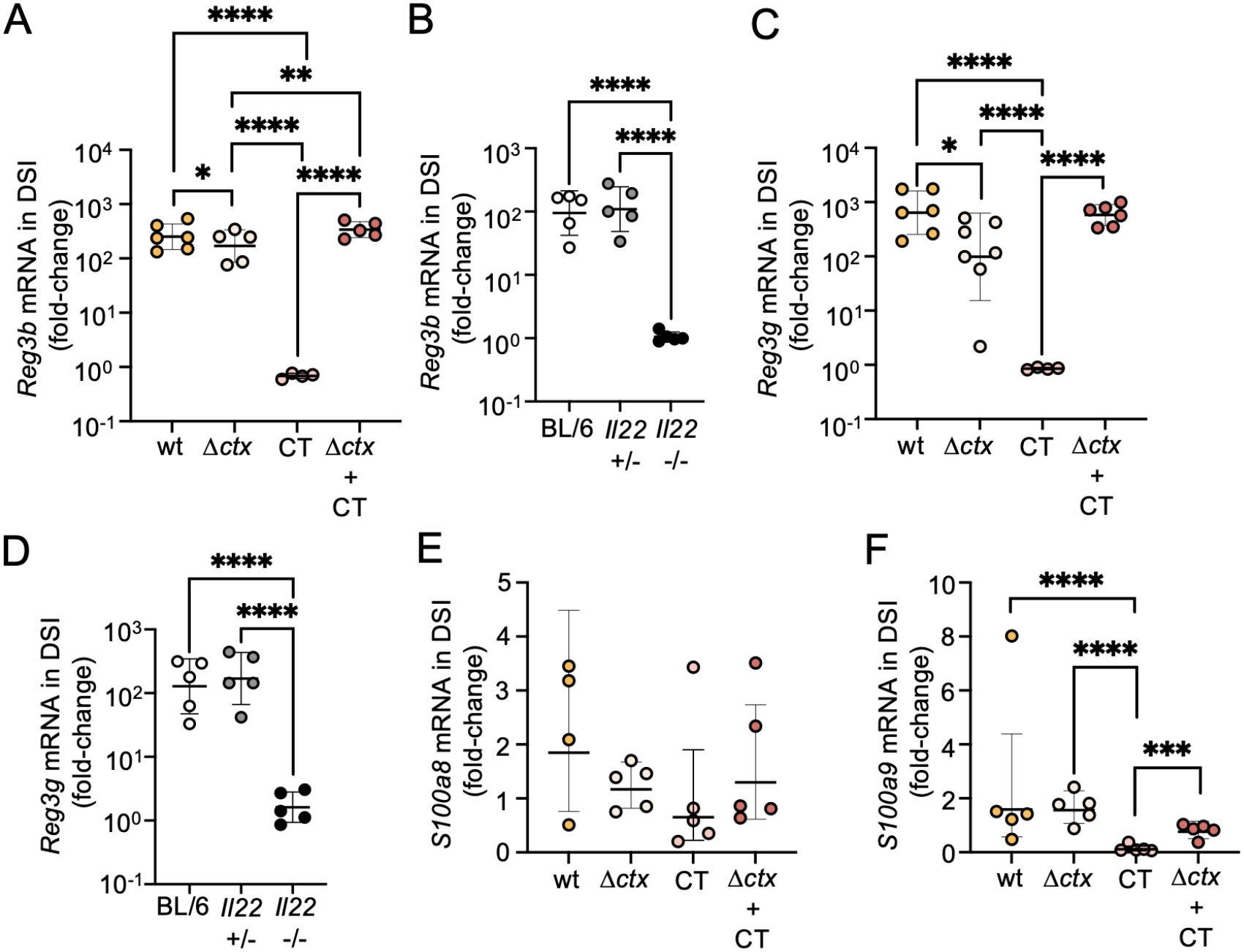
Antimicrobial peptide expression in the distal small intestine during *V. cholerae* infection. Expression of (A) *Reg3b* and (C) *Reg3g* was measured by RT-qPCR in the distal small intestine (DSI) of mice infected with wild-type *V. cholerae*, infected with Δ*ctx*, treated with purified CT alone, or infected with Δ*ctx* with concurrent administration of purified CT. Expression of (B) *Reg3b* and (D) *Reg3g* was measured by RT-qPCR in the DSI of C57BL/6, *Il22*+/−, and *Il22*−/− mice infected with wild-type *V. cholerae*. Expression of (E) *S100a8* and (F) *S100a9* was measured by RT-qPCR in the DSI of mice infected with wild-type *V. cholerae*, infected with Δ*ctx*, treated with purified CT alone, or infected with Δ*ctx* with concurrent administration of purified CT. Data are shown as geometric mean ± geometric SD. One-way ANOVA followed by Tukey’s multiple comparisons test was used for statistical analysis. \**P* < 0.05, \*\**P* < 0.01, \*\*\**P* < 0.001, and \*\*\*\**P* < 0.0001.

**Table S1.**
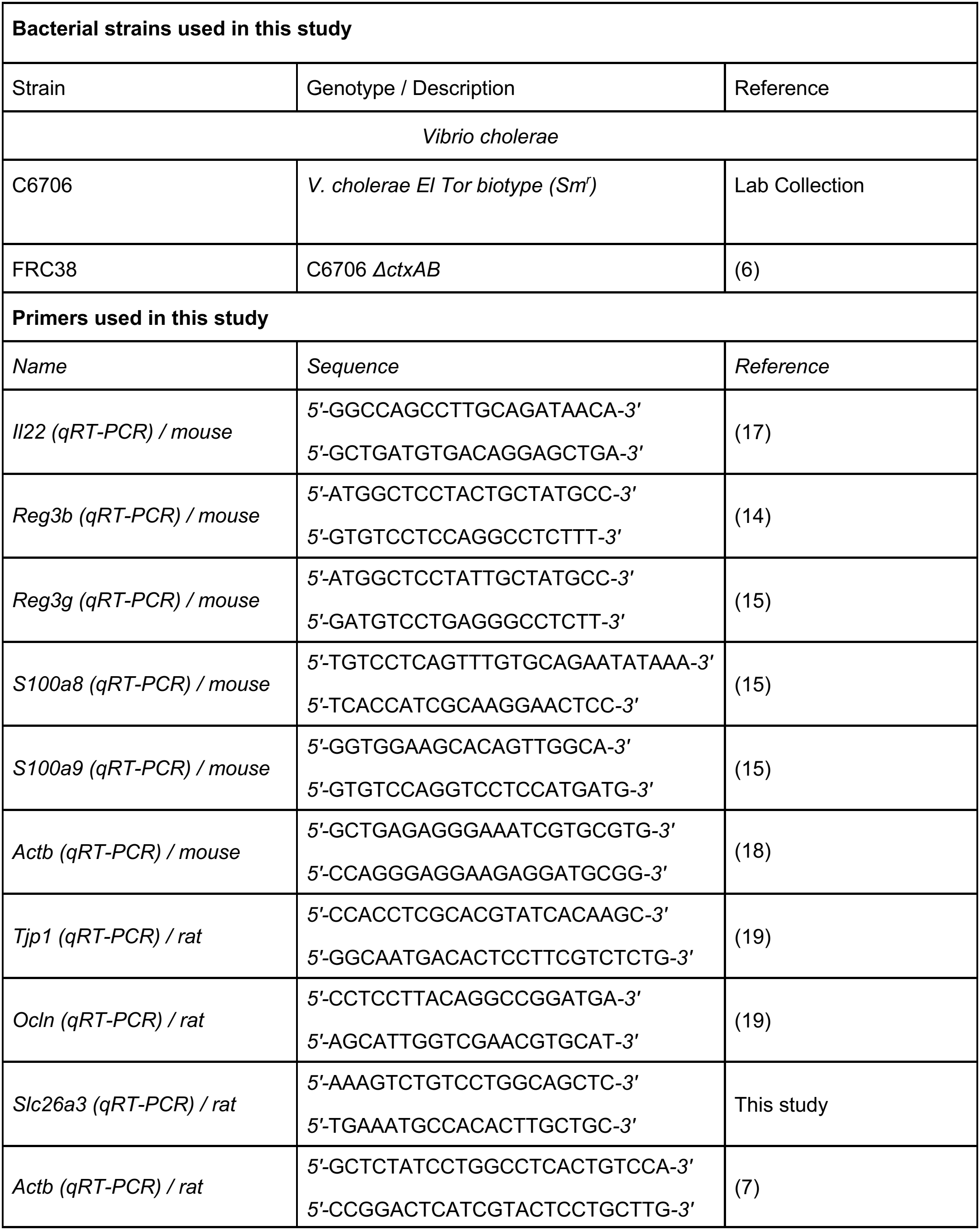
Strains and primers used in this study.

## References

1. World Health Organization. Cholera. https://www.who.int/news-room/fact-sheets/detail/cholera (2026).

2. Kanungo, S., Azman, A. S., Ramamurthy, T., Deen, J. & Dutta, S. Cholera. Lancet 399, 1429–1440 (2022).

3. De Haan, L. & Hirst, T. R. Cholera toxin: a paradigm for multi-functional engagement of cellular mechanisms. Mol. Membr. Biol. 21, 77–92 (2004).

4. Lavelle, E. C. et al. Effects of cholera toxin on innate and adaptive immunity and its application as an immunomodulatory agent. J. Leukoc. Biol. 75, 756–763 (2004).

5. Tsai, H.-C. & Wu, R. Mechanisms of cholera toxin in the modulation of TH17 responses. Crit. Rev. Immunol. 35, 135–152 (2015).

6. Rivera-Chávez, F. & Mekalanos, J. J. Cholera toxin promotes pathogen acquisition of host-derived nutrients. Nature 572, 244–248 (2019).

7. Gutierrez, M. de la Paz et al. Cholera-toxin-induced disease generates epithelial-cell-derived L-lactate that promotes *Vibrio cholerae* growth in the small intestine. Cell Rep. 45, 117509 (2026).

8. Valeri, M. & Raffatellu, M. Cytokines IL-17 and IL-22 in the host response to infection. Pathog. Dis. 74, ftw111 (2016).

9. Parks, O. B., Pociask, D. A., Hodzic, Z., Kolls, J. K. & Good, M. Interleukin-22 signaling in the regulation of intestinal health and disease. Front. Cell Dev. Biol. 3, 85 (2016).

10. Chen, L. et al. IL-23 activates innate lymphoid cells to promote neonatal intestinal pathology. Mucosal Immunol. 8, 390–402 (2015).

11. Deen, J. L., et al. The high burden of cholera in children: comparison of incidence from endemic areas in Asia and Africa. PLoS Negl. Trop. Dis. 2, e173 (2008).

12. Suzuki, M. et al. IL-22 promotes genesis of small intestinal secretory cells that protect against cholera in mice. Nat. Microbiol. 11, 1949–1966 (2026).

13. Mishra, V., Kozik, Z., Biswas, P. et al. Rehydration rescues *Il22*−/− mice from lethal *Citrobacter rodentium* infection. Nat. Commun. 17, 306 (2026).

14. Zheng, Y. et al. Interleukin-22 mediates early host defense against attaching and effacing bacterial pathogens. Nat. Med. 14, 282–289 (2008).

15. Behnsen, J. et al. The cytokine IL-22 promotes pathogen colonization by suppressing related commensal bacteria. Immunity 40, 262–273 (2014).

16. Wang, L. et al. Intestinal REG3 lectins protect against alcoholic steatohepatitis by reducing mucosa-associated microbiota and preventing bacterial translocation. Cell Host Microbe 19, 227–239 (2016).

17. Gül, E., et al. *Salmonella* T3SS-2 virulence enhances gut-luminal colonization by enabling chemotaxis-dependent exploitation of intestinal inflammation. Cell Rep. 43, 113925 (2024).

18. Becker, S. et al. Bacteria regulate intestinal epithelial cell differentiation factors both in vitro and in vivo. PLoS One 8, e55620 (2013).

19. Fan, J., Li, T.-J. & Zhao, X.-H. Barrier-promoting efficiency of two bioactive flavonols quercetin and myricetin on rat intestinal epithelial (IEC-6) cells via suppressing Rho activation. RSC Adv. 10, 27249–27258 (2020).

